# Reconciling AI and X-ray with FoldX^Pro^, repair it first

**DOI:** 10.64898/2026.12.09.771872

**Authors:** Ania de la Nuez Veulens, Rob van der Kant, Frederic Rousseau, Joost Schymkowitz, Javier Delgado, Luis Serrano

**Affiliations:** Centre for Genomic Regulation (CRG), The Barcelona Institute for Science and Technology, Dr. Aiguader 88, 08003 Barcelona, Spain; Switch Laboratory, VIB Center for Neuroscience Leuven, Herestraat 49, 3000 Leuven, Belgium; Switch Laboratory, Department of Cellular and Molecular Medicine, KU Leuven, Herestraat 49, 3000 Leuven, Belgium; Switch Laboratory, VIB Center for AI and Computational Biology, Leuven, Herestraat 49, 3000 Leuven, Belgium; Universitat Pompeu Fabra (UPF), Barcelona, Spain; ICREA, Pg. Lluis Companys 23, 08010 Barcelona, Spain

## Abstract

Artificial intelligence has revolutionized protein structure prediction, generating models with accuracy approaching that of experimentally determined structures. Here, we show that these models are, paradoxically, too perfect when compared with X-ray structures determined at atomic resolution (≤1 Å). AlphaFold-3 and Boltz-2 models accurately reproduce average backbone geometries but exhibit substantially reduced variability in bond lengths and angles, a feature not captured by confidence scores or global accuracy measures. To overcome this limitation, we developed FoldX^Pro^, a new version of the FoldX suite that incorporates local backbone movements using fragments derived from X-ray protein structures, with the regions to be repaired detected by a sequence-context-dependent torsional energy term (TorX). By combining backbone relaxation with side-chain optimization, FoldX^Pro^ partially restores the geometric variability observed in experimental structures, increasing their structural realism. It also improves predictions of mutation-induced stability changes (ΔΔG) for both experimental and AI-generated structures, in a manually curated benchmark of 2,427 mutations in 122 proteins with X-ray structures and reliable experimental ΔΔG values. Importantly, repairing AI-generated structures reduced prediction errors approaching the accuracy achieved using experimental structures. Our results demonstrate that structural repair with experimentally derived backbone flexibility improves the suitability of both experimental and AI-generated structures for energetic calculations and protein engineering, narrowing the gap between AI predictions and X-ray data.

The algorithm is publicly available for academics under the name of FoldX^Pro^ at https://foldxsuite.crg.eu/.

## Introduction

Accurately modeling how mutations affect protein stability, binding, and function is a foundational goal in structural biology, with broad relevance for understanding disease, guiding protein engineering, and improving structural models. It has been shown that using structures of high quality improves the prediction of mutation effects^1^. On the other hand, AI methods like AlphaFold-2^2^, AlphaFold-3 (AF3)^2,3^ and the open Boltz-2^4^ are commonly used to generate atomic models that are exploited, in practice, as if they were experimental, for stability and mutation-effect prediction, docking and design. However, whether these AI-generated models are accurate enough for such calculations remains an open question. The confidence scores of these predictors (pLDDT, ranking scores, and confidence scores) report expected coordinate accuracy, not physical validity. Analyses of performance on predicted vs. experimental structures indicate that small errors or strains in backbone geometry of input structures can significantly influence the accuracy of ΔΔG predictions by first-principle force fields like FoldX^5^.

In a companion study, we introduced WhatRes, a framework that evaluates structural realism by comparing local geometric features with those observed in experimental structures^6^. This analysis revealed that AI-generated models tend to exhibit excessively idealized geometries. Here we have compared average backbone bond lengths and angles determined from X-ray structures at atomic resolution (≤1 Å) with AI-generated models and found that Boltz-2 reproduce average backbone bond lengths and angles but exhibit substantially reduced geometric variability, while AF3 shows deviations from the averages as well as reduced geometric variability. These differences are particularly relevant for structure-based energy calculations, as small deviations in local geometry can influence atomic interactions and consequently the predicted energetic effects of mutations. This raises the question of whether introducing experimentally observed geometric variability into AI-generated models could improve their suitability for energetic calculations using first-principle force fields.

To see if this is the case we first developed FoldX^Pro^, a new version of FoldX^7,8^ that incorporates backbone flexibility into structural repair and mutation modelling protocols. FoldX has been widely used to interpret disease-associated mutations and to engineer proteins and their interactions with other proteins, DNA, RNA and small molecules^9–13^, but it keeps the protein backbone fixed^14^. Previous attempts to introduce backbone flexibility combined FoldX with molecular dynamics^15,16^ or homology models^17–19^, or used alternative scoring frameworks^20^, and therefore moved the backbone outside the FoldX energy function. To incorporate backbone flexibility within the FoldX energy function we developed a fragment-based approach that allows local backbone rearrangements using protein fragments extracted from experimentally determined protein structures. FoldX^Pro^ uses a torsional energy function (TorX) derived from the conformational distributions of all 8,000 possible amino acid triplets to detect local backbone regions with unfavourable conformations, which are then remodelled with experimentally derived fragments and evaluated with the FoldX energy function. Consequently, FoldX^Pro^ can both refine the geometry of existing experimental and AI predicted structures and accommodate backbone rearrangements induced by amino acid substitutions.

We evaluated FoldX^Pro^ using a benchmark of 2,427 experimentally characterized mutations that led to the development of FoldX5.1^21^ and compared its performance on experimental structures and AI models generated by AF3^2,3^ and Boltz-2^4^. We show that allowing backbone movements improves the prediction of mutation-induced stability changes, particularly for those that introduce steric clashes requiring local backbone rearrangements. Furthermore, repairing AI generated structures with FoldX^Pro^ partially restores backbone lengths and angles variability increasing their structural realism and improves the accuracy of mutation-effect predictions. Importantly, after structural refinement, AI-generated structures approach the predictive performance for changes in stability upon mutation obtained using experimental structures. Together, these results show that local backbone refinement with FoldX^Pro^ improves predictions of mutation-induced changes in protein stability for both experimental and AI-generated structures. These findings support the use of FoldX^Pro^ in combination with AI-based structure prediction in computational protein engineering.

## Results

### AI-generated protein structures miss local geometric variability

In experimental structures, backbone bond lengths and angles vary systematically with the local φ/ψ conformation^22^. Because energy functions depend directly on interatomic distances and angles, this variability if real needs to be accounted for and see if it is reflected in AI generated structures. To see if this is the case we compared the backbone geometries of AF3 and Boltz-2 models of the 122 wild-type proteins of the FoldX Stability Dataset (FSDv2, see below), taking for each protein the top-ranked of five models (AF3 ranking score, RS; Boltz-2 confidence score, CS), with a reference set of 1,511 X-ray structures determined at atomic resolutions ≤1.0 Å (SuppTable 1; see Methods).

Boltz-2 reproduced the average backbone bond lengths and angles of the experimental structures, with mean differences of 0.1-0.2 standard deviations (SD) in the descriptors shown in Figure 1A, whereas AF3 deviated more from the X-ray means (0.2-0.4 SD; Figure 1A and SuppTable 1). Across the 10 backbone bond lengths and angles, Boltz-2 remained within 0.3 SD, whereas AF3 deviated by up to 0.73 SD (CA-C bond) and 0.77 SD (C-N-CA angle) (SuppTable1). However, their geometric distributions were substantially narrower. Depending on the descriptor, backbone bond lengths in AI-generated structures displayed only 24-57% of the variability observed in the high-resolution experimental reference set, while bond angles displayed 41-88% (SuppTable1). Thus, despite their structural accuracy, AI-generated models exhibit systematically over-idealized local geometries that do not fully reproduce the variability present in experimentally determined protein structures at atomic resolution. That the variability observed in X-ray structures solved at atomic resolution is real can be seen when looking at for example the angle between the peptide bond plane and the CA-Cβ vector of the 20 aa (Figure 1B). It can be seen that Pro, aliphatic β-branched residues, as well as Asn and to a lesser extent Asp have slightly different angles on average than the rest of the aa. The relative differences (but not absolute numbers) are captured by AF3 but not by Boltz-2. As indicated above the SD is also narrower for AI models. This angle is important since placing side chains on the CA-Cβ vector could result in significant differences at the tip of longer side chains (See Figure 1C). This raises the question of whether introducing experimentally observed geometric variability into AI-generated models could improve their suitability for energetic calculations using first-principle force fields. To see if this is the case we developed FoldX^Pro^, which introduces local backbone movements using peptide fragments derived from experimentally determined structures^23^

**Figure 1.**
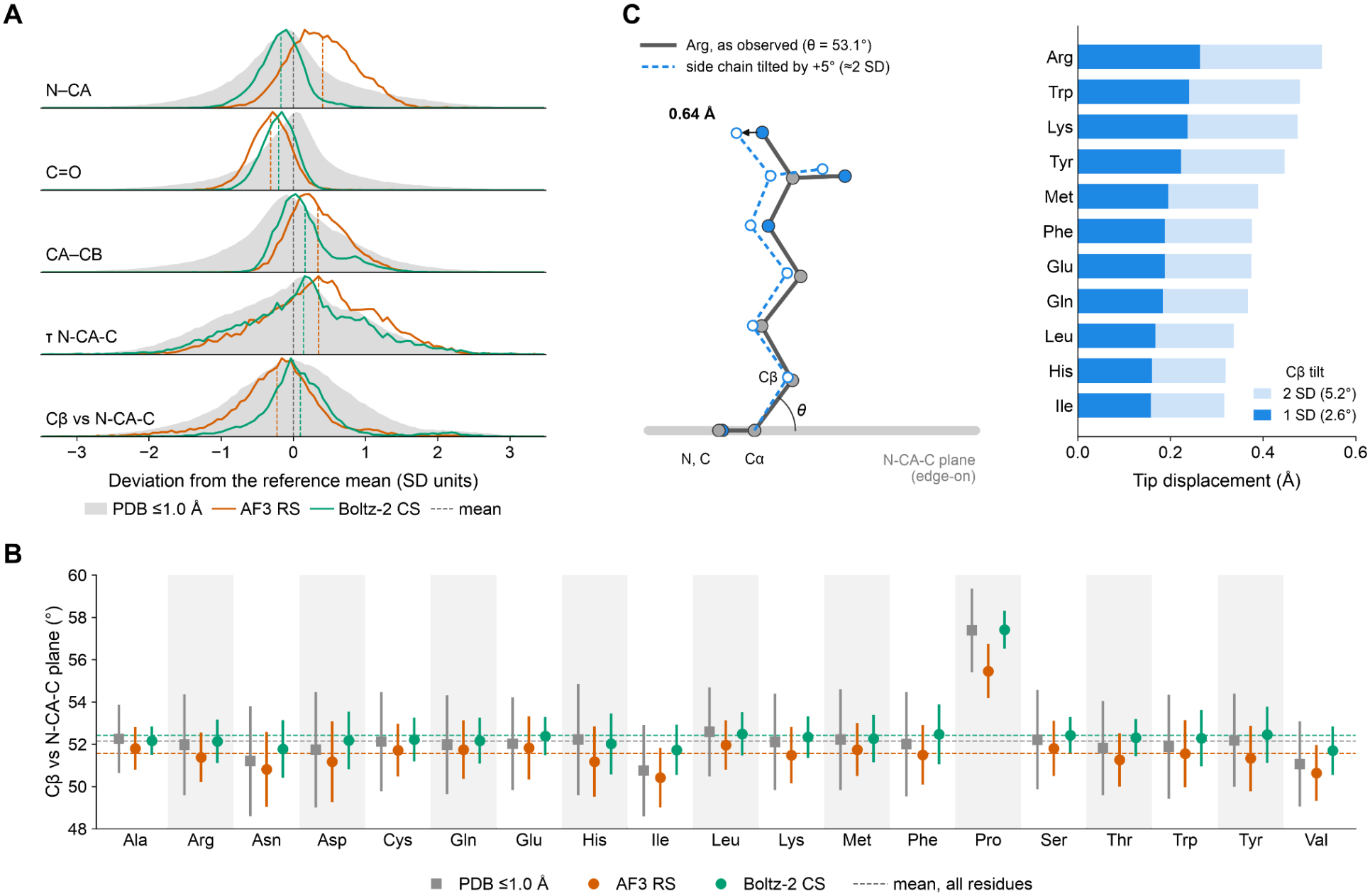
AI-generated structures miss local geometric variability. (A) Distributions of some selected backbone descriptors for AF3 RS (orange) and Boltz-2 CS (green) models of the 122 FSDv2 proteins (top-ranked model by the AF3 ranking score, RS, and by the Boltz-2 confidence score, CS) as predicted, in units of the standard deviation of a reference set of 1,511 X-ray structures at ≤ 1.0 Å resolution (grey). Each curve is scaled to the same peak height. Dashed lines are the means. (B) Angle between the Cα→Cβ vector and the N-Cα-C plane for each residue type (mean ± SD; glycine excluded) in the reference set (grey squares) and in AF3 RS (orange) and Boltz-2 CS (green) models; dashed lines are the means over all residues of each set, in the same colours. (C) Effect of this angle on side-chain placement. Left, Arg145 of PDB 3AKS seen along the tilt axis (N-Cα-C plane edge-on), as observed (θ = 53.1°, solid) and with the side chain tilted rigidly by +5° (about 2 SD of the reference; dashed), which moves the guanidinium nitrogen by 0.64 Å. Right, mean displacement of the side-chain tip for a tilt of 1 SD (2.6°) and 2 SD (5.2°), over all residues of each type in the reference set. Data for A-C are given in SuppTable1.

### FoldX^Pro^ incorporates experimentally derived backbone flexibility

FoldX^Pro^, introduces local backbone movements using peptide fragments derived from experimentally determined structures^23^. To implement this approach, we constructed two fragment libraries from the Protein Data Bank (PDB)^24^. PDB structures were digested into peptide fragments using FoldX^Pro^ built-in commands (see Methods). PepXDB_5k contains fragments extracted from approximately 5,000 crystal structures determined at resolutions ≤1.5 Å and was used to generate local backbone movements. PepXDB_120k contains approximately 70 million tripeptides extracted from 120,000 crystal structures determined at resolutions ≤2.5 Å and was used to derive a new sequence-dependent torsional energy term, TorX (see Methods). Unlike the original FoldX main-chain entropy term, which was based on the Ramachandran distributions^25^ of individual amino acids, TorX considers the identity of the two neighbouring residues^26^. The resulting 8,000 tripeptide-specific density maps describe the conformational preferences of each central amino acid within its immediate sequence context and are provided in the Supplementary Materials.

The importance of this sequence context is illustrated in Figure 2. Single 180° rotations for ϕ,ψ angles are sterically hindered by repulsions created by the oxygen of the peptide bonds and the side chains, only allowing certain flat representations (Figure 2A). Tripeptides constitute the minimal informative unit for TorX, encompassing the immediate residue environment required to describe the torsional state of the central residue while remaining compatible with the short correlation length of backbone dynamics (Figure 2B). Although the backbone of an amino acid can adopt a broad range of conformations, the accessible regions of the Ramachandran plot depend strongly on its neighbouring residues. For example, isoleucine displays different favoured phi and psi angles depending on the neighbouring residues (Figure 2C-E). These differences are also apparent in the three-dimensional distributions of the corresponding peptide backbones (Figure 2D,2F). By encoding these experimentally observed conformational preferences (see Methods), TorX allows FoldX^Pro^ to detect, in a sequence-dependent manner, the local backbone regions whose conformation is unfavourable and should be repaired.

**Figure 2:**
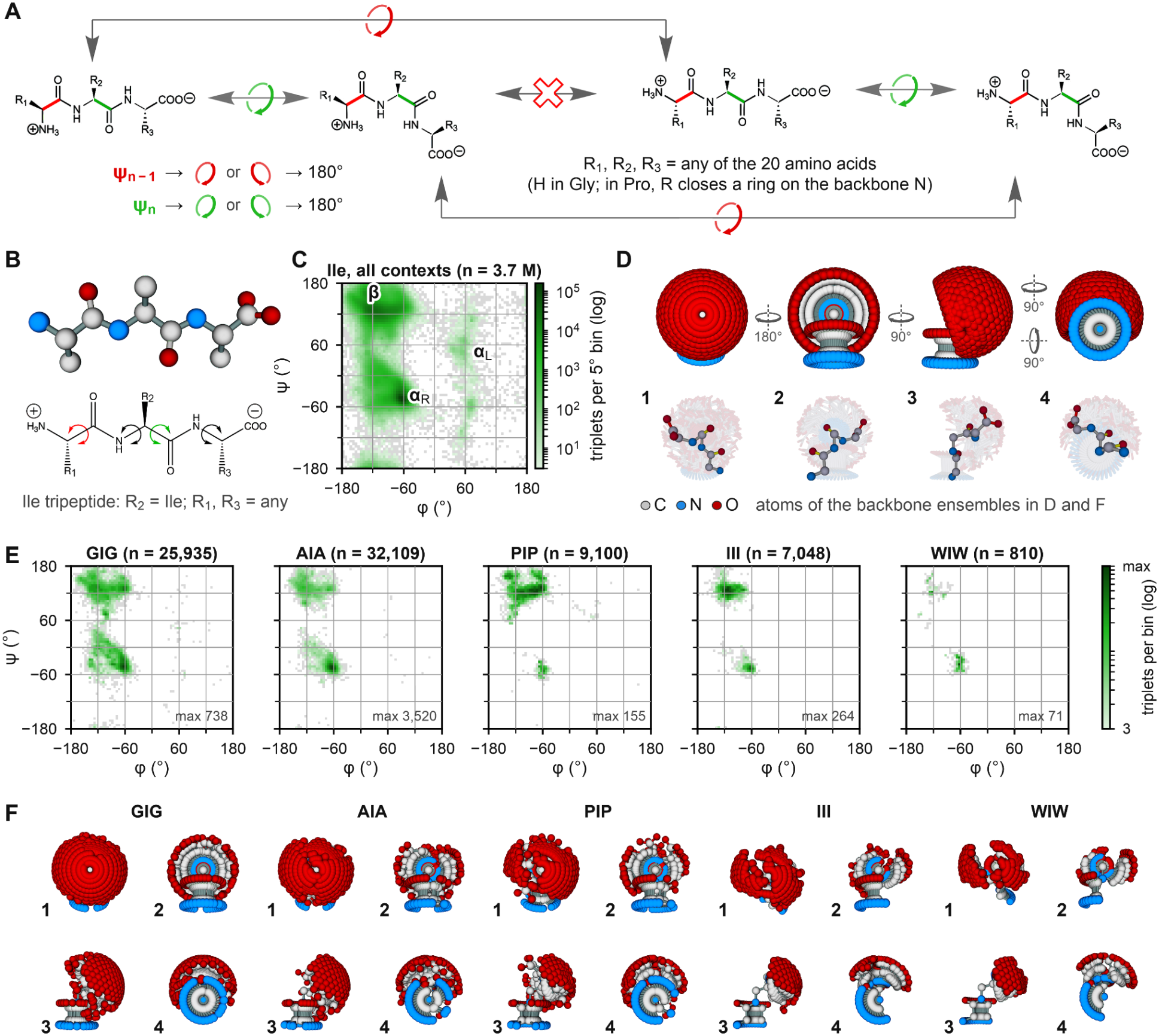
A) Conformational changes allowed by single bond rotation. Ramachandran landscape generation requires overcoming energetic barriers by rotation of more than one residue at a time. Coloured bonds are the freely rotating ones (ψn-1, red; ψn, green). The four conformers show the configuration of the angles: ψn-1-ϕn-ψn-ϕn+1; B) Ile tripeptide (R1-Ile-R3) in 3D (top) and flat representation (bottom), the curved arrows represent the rotational degrees of freedom for a free tripeptide; C) Ramachandran plot for all triplets from PepXDB_120k containing isoleucine as central residue (5° bins; logarithmic colour scale; grey, bins with fewer than 3 triplets); D) Accessible backbone volume of Ile triplets: superimposition of the backbone atoms of all Ile-centred triplets of PepXDB_120k, one representative per 10° (φ,ψ) bin, shown from four orientations (1-4). Below each view, a single triplet (ball-and-stick) over the faded ensemble shows the orientation of the backbone in that view (stick); C, grey; N, blue; O, red. The same four orientations are used in F; E) Ramachandran plots for all triplets from PepXDB_120k containing isoleucine as central residue and different surrounding residues: GIG (Gly-Ile-Gly), AIA (Ala-Ile-Ala), PIP (Pro-Ile-Pro), III (Ile-Ile-Ile) and WIW (Trp-Ile-Trp), each on its own logarithmic colour scale; F) As in D, for the Gly-Ile-Gly, Ala-Ile-Ala, Pro-Ile-Pro, Ile-Ile-Ile and Trp-Ile-Trp triplets; numbers, orientation as in D.

### TorX tracks crystallographic resolution

We first evaluated the ability of TorX to distinguish structures of different experimental quality using two structurally diverse protein families: 30 SH3 domains and 482 T4 lysozyme structures (see Methods). For both families, global TorX energy increased with worsening crystallographic resolution (Figure 3A-B, SuppTable2), with Pearson correlation coefficients of 0.48 and 0.58, respectively. This increase was associated with a greater proportion of residues with high local torsional energy (TorX > 7 kcal/mol; from 11 to 15% in SH3 domains and from 23 to 31% in T4 lysozyme; Figure 3C-D), whereas the median energy per residue changed by at most 0.2 kcal/mol across resolution bins (SuppTable2). These results indicate that TorX is sensitive to local deviations in backbone geometry and can contribute to identifying regions suitable for structural refinement.

**Figure 3:**
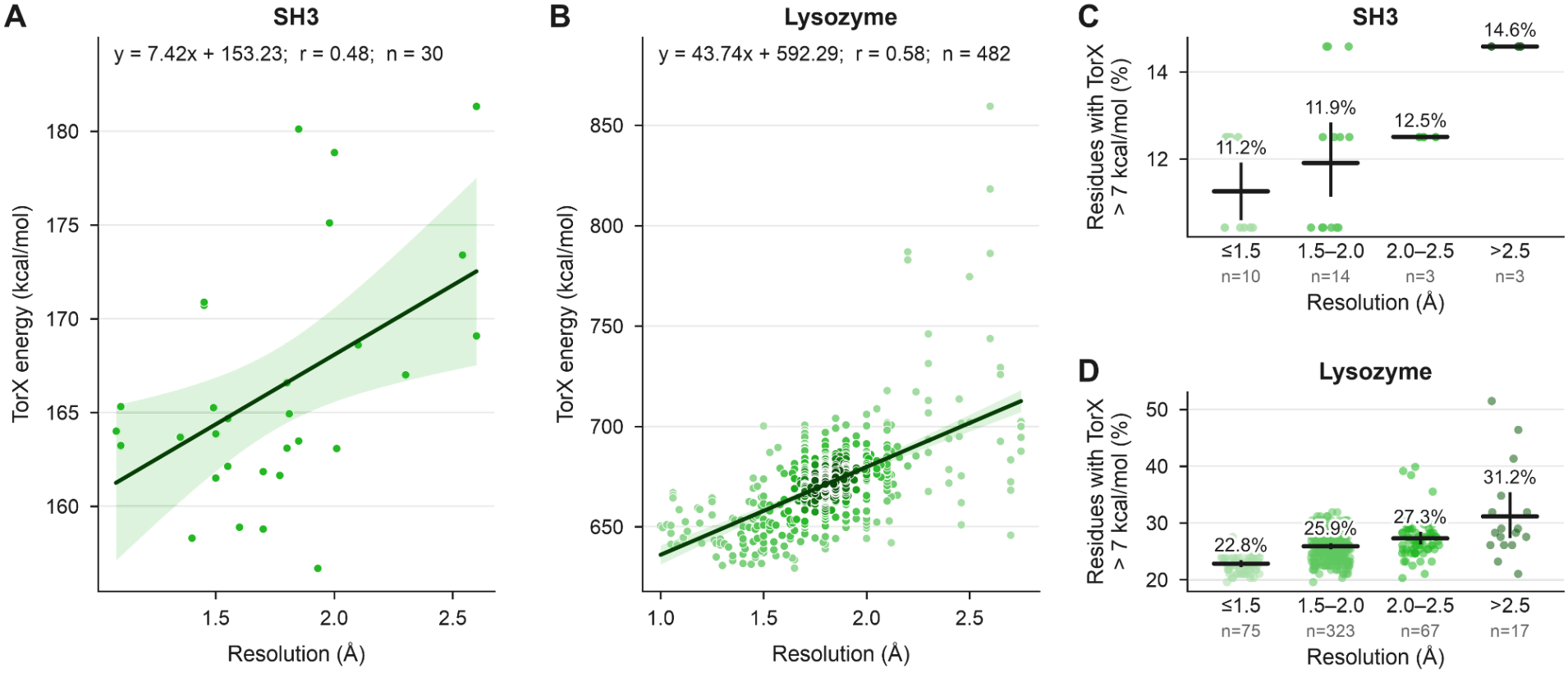
TorX energy of crystal structures as a function of resolution. (A, B) Global TorX energy versus resolution for SH3 domains (A; n = 30) and T4 lysozyme (B; n = 482); least-squares fits with 95% confidence bands; fit equations and Pearson r are shown in each panel. (C, D) Percentage of residues with TorX > 7 kcal/mol in each resolution bin (n, number of structures); error bars, 95% confidence intervals from a bootstrap over structures, not shown for bins with fewer than five structures. Data are given in SuppTable2.

### Bridging routine

To introduce backbone flexibility, FoldX^Pro^ uses a new fragment-replacement procedure, termed Bridging (Figure 4). Although PepXDB_5k contains fragments of 3 to 45 residues for other applications, short fragments are sufficient here. The rationale is that backbone torsional fluctuations are correlated over only a few neighbouring residues^27^. If a larger number of conformations must be explored, fragments can be retrieved from PepXDB_120k. The geometrical descriptors of every peptide (Figure 4A-B) are precomputed and stored in the database, which makes fragment retrieval precise, adaptable, and fast (see Methods). The Bridging procedure identifies experimentally observed peptide fragments geometrically compatible with the residues flanking a selected region, inserts alternative backbone conformations and optimizes the surrounding side chains using the FoldX energy function. Conformations introducing backbone clashes are discarded, and the remaining structures are evaluated using the FoldX energy function. Bridging is used in two workflows: structural repair (BackboneMove command), which optimizes local backbone regions before conventional side-chain repair with RepairPDB, and mutation modelling (BuildModelBBMove command), which explores backbone and sidechain movements that accommodate amino acid substitutions (Figure 4C-D). In this paper BackboneMove and BuildModelBBMove used three-residue fragments for the backbone movements. Importantly, the same backbone conformations are considered for the reference wild-type and mutant structures, minimizing differences arising from the modelling procedure itself.

**Figure 4:**
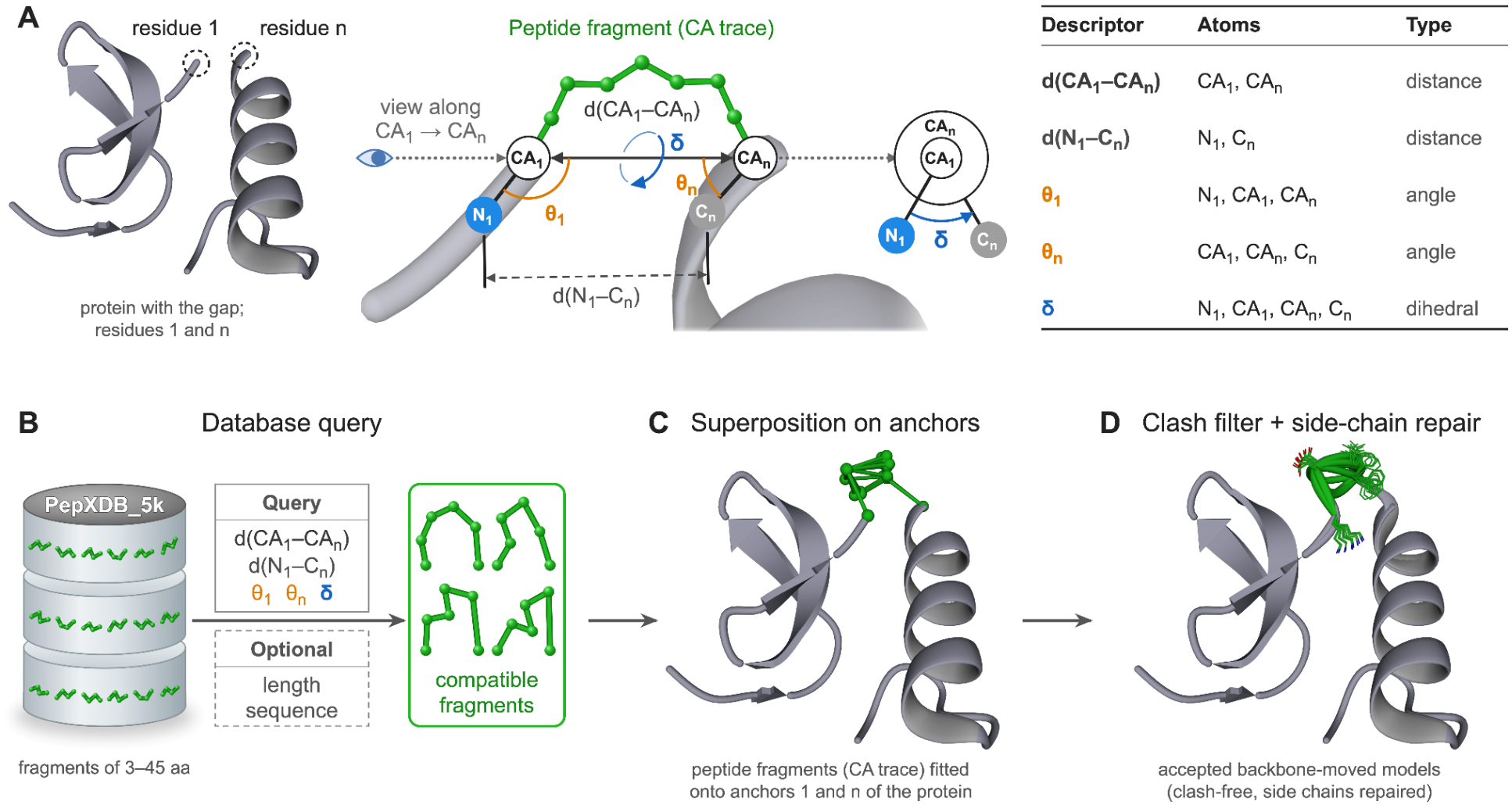
Bridging routine in FoldX^Pro^. A) Geometrical descriptors of the bridging region, computed from atoms of the anchoring residues 1 and n: CA1-CAn distance, N1-Cn distance, N1-CA1-CAn (θ1) and CA1-CAn-Cn (θn) angles, and N1-CA1-CAn-Cn dihedral angle (δ), shown as a Newman projection along the CA1-CAn axis. Left, protein with the region to be rebuilt removed; centre, a PepXDB peptide fragment (CA trace) bridging the anchors. B) PepXDB_5k (fragments of 3-45 residues) is queried with the computed descriptors and, optionally, the bridge (database fragment) length or sequence mismatches. The query retrieves fragments that are geometrically compatible with the anchoring points. C) Fragments (green) are superimposed onto the anchoring residues, the backbone coordinates of the region are substituted by those of the fragment, and side chains are translated. D) Resulting structures are filtered for backbone-backbone clashes, and fragment side chains are self-mutated, moving neighbours to repair the local fragment neighbourhood (side chains drawn for illustration on the superimposed fragments).

Together, these developments allow FoldX^Pro^ to optimize both backbone and side-chain conformations while retaining the empirical energy framework of FoldX.

### Backbone movement improves stability prediction upon mutation

We first examined whether allowing backbone movements could improve structural repair and the modelling of mutations that cannot be accommodated by side-chain rearrangements alone. In the β-lactamase PC1 structure (PDB 1BLC), backbone refinement shifted residues 89-92 by up to 0.95 Å, allowing the formation or strengthening of several hydrogen bonds and reducing local steric clashes (Figure 5A-C). This rearrangement lowered the energy of residues 83-93 by 3.3 kcal/mol and the total protein energy by 8.5 kcal/mol.

**Figure 5:**
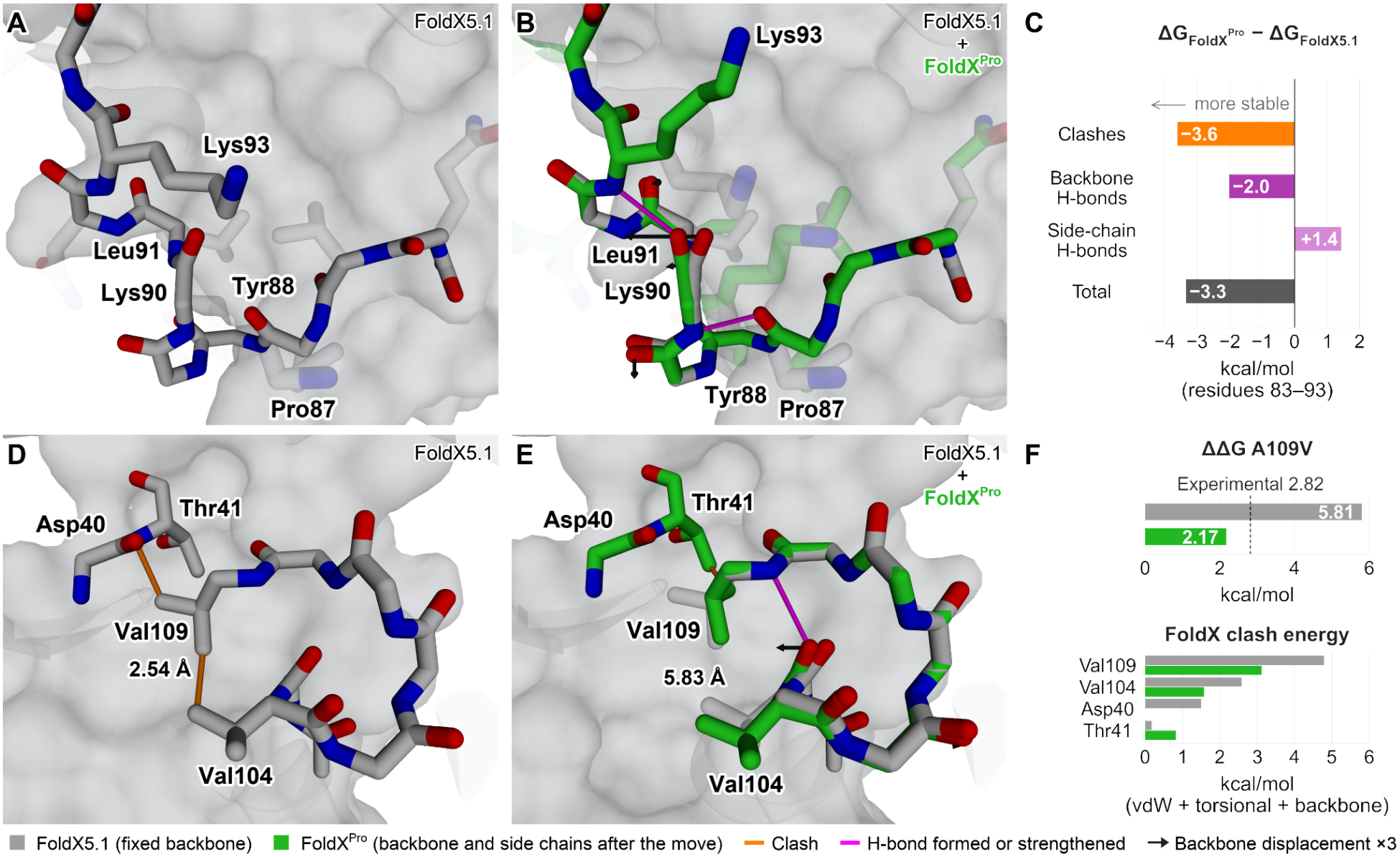
Backbone relaxation relieves clashes and lets side chains rearrange. FoldX5.1 models (grey sticks; RepairPDB+BuildModel computed with FoldX^Pro^ with TorX and backbone moves disabled), are compared with FoldX^Pro^ models (green sticks; BackboneMove+RepairPDB+BuildModelBBMove); in the FoldX^Pro^ panels the side chains of the FoldX5.1 model are shown in grey. (A-C) β-lactamase PC1 (PDB 1BLC), residues 83-94. (A) FoldX5.1: side-chain repair only (RepairPDB). (B) FoldX^Pro^: BackboneMove+RepairPDB; residues 89-92 shift by up to 0.95 Å and three backbone hydrogen bonds are formed or strengthened (magenta). (C) Change of the free-energy terms (ΔG, FoldX^Pro^ − FoldX5.1) summed over residues 83-93. (D-F) Staphylococcal nuclease (PDB 1EY0), mutation A109V. (D) FoldX5.1 (fixed backbone): Val109 clashes with Val104 (2.54 Å between Val109 Cγ1 and Val104 Cγ2) and with the carbonyl of Asp40 (orange lines). (E) FoldX^Pro^ (BuildModelBBMove): residues 103-105 shift by up to 0.59 Å, Val104 rotates away from Val109 (5.83 Å), the clash with Asp40 disappears and the Val109 N-Leu103 O hydrogen bond is strengthened; a smaller contact with Thr41 appears. (F) Top, ΔΔG predicted with FoldX5.1 (5.81 kcal/mol) and FoldX^Pro^ (2.17 kcal/mol), compared with the experimental value (2.82 kcal/mol, dashed line). Bottom, FoldX clash energy (van der Waals, torsional and backbone clash terms) of Val109, Val104, Asp40 and Thr41.

The importance of backbone flexibility was particularly evident for mutations introducing steric conflicts. In staphylococcal nuclease (PDB 1EY0), the A109V mutation introduces a β-branched side chain that clashes with Val104 and with the carbonyl of Asp40 when modelled on a fixed backbone. Consequently, FoldX5.1 predicts a destabilizing effect of 5.81 kcal/mol, compared with the experimental ΔΔG of 2.82 kcal/mol. Allowing local backbone rearrangements with FoldX^Pro^ shifts residues 103-105 by up to 0.59 Å; Val104 rotates away from Val109, the clash with Asp40 disappears and the Val109 N-Leu103 O hydrogen bond is strengthened, lowering the clash energy of Val109 from 4.8 to 3.1 kcal/mol and the predicted ΔΔG to 2.17 kcal/mol (Figure 5D-F). This example illustrates how relatively small backbone movements can substantially improve energetic predictions.

### FSDv2 ΔΔG predictions on X-ray and AI generated structures

To test the backbone movements we next evaluated FoldX^Pro^ on the FoldX Stability Dataset version 2 (FSDv2), comprising 2,427 experimentally characterized single-point mutations (SuppTable3). Wild-type reference structures were used unrepaired (raw), after backbone repair (BM) with FoldX^Pro^, followed or not by side-chain repair (Rep), or, in the case of FoldX5.1, after side-chain repair alone (see Methods). Although mega-scale proteolysis experiments now provide folding stabilities for hundreds of thousands of variants^28^, these cover small protein domains of 40-72 residues that mostly lack experimental structures. FSDv2 was chosen because each mutation is linked to a wild-type crystal structure determined at ≤2.5 Å and to a manually curated experimental ΔΔG. Both are required here: comparing experimental with AI-generated starting structures (see below) needs a crystallographic reference for every protein, and resolving differences of a few hundredths of a kcal/mol in RMSE needs experimental values whose uncertainty does not exceed the effect being measured.

Across the complete dataset, FoldX^Pro^ reduced the root-mean-square error (RMSE) from 1.29 kcal/mol with FoldX5.1 to 1.25 kcal/mol, and the mean absolute error (MAE) from 0.96 to 0.94 kcal/mol (Figure 6A), whereas the Pearson correlation coefficient was essentially unchanged (r = 0.71 with FoldX5.1 and 0.70 with FoldX^Pro^; difference not significant, protein-level bootstrap p = 0.68). The reduction in RMSE was significant (protein-level bootstrap p = 0.023), as was the reduction in absolute error in a paired t-test (p = 0.032) and, marginally, in the Wilcoxon signed-rank test (p = 0.041), although the median paired difference was below 0.001 kcal/mol, indicating that the overall improvement was driven primarily by corrections of a subset of large prediction errors.

**Figure 6:**
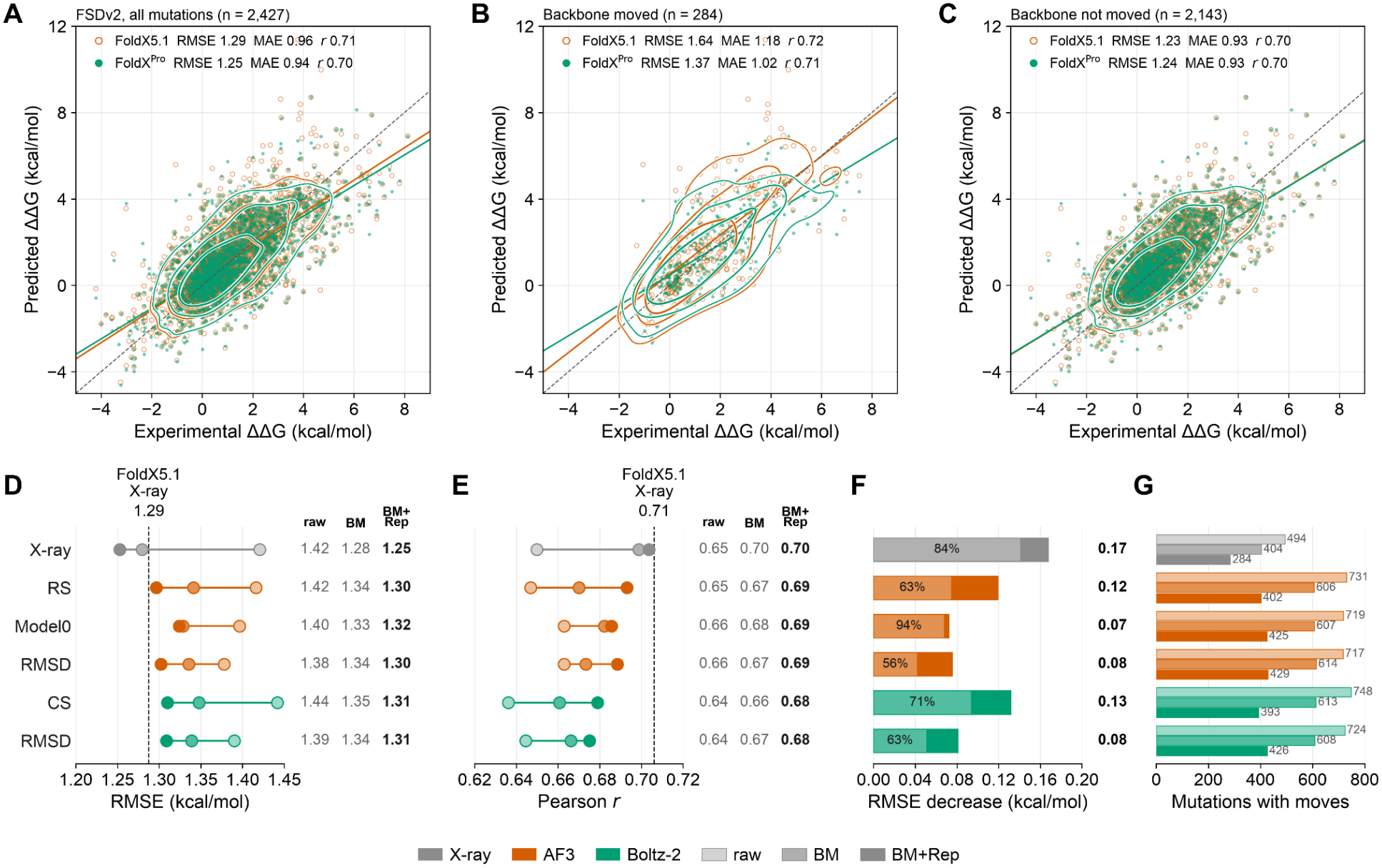
Accuracy of FoldX^Pro^ ΔΔG predictions of experimental and AI-predicted structures. (A-C) Predicted values versus experimental ΔΔG (kcal/mol) for the FSDv2 dataset calculated with FoldX5.1 (empty orange circles) and FoldX^Pro^ (filled green dots) on only side chain repaired crystal structures (*RepairPDB* for FoldX5.1), and both backbone and side chain repaired (BackboneMove+*RepairPDB* for FoldX^Pro^). Contour lines are kernel density estimates enclosing 50%, 75% and 90% of the points of each method. (A) All 2,427 mutations. (B) Subset of 284 mutations in which FoldX^Pro^ moved the backbone. (C) Subset of 2,143 mutations that did not require moving the backbone. (D) RMSE of FoldX^Pro^ ΔΔG predictions against experimental values for crystal structures (X-ray, grey) and AF3 (RS, Model0, RMSD; orange) and Boltz-2 (CS, RMSD; green) models. For each set, the three connected dots give the RMSE of the unrepaired structures (raw), after *BackboneMove* only (BM) and after *BackboneMove*+*RepairPDB* (BM+Rep). Dashed line corresponds to FoldX5.1 on crystal structures repaired with *RepairPDB* (1.29 kcal/mol). (E) Pearson correlation coefficient (r) of the same predictions, with the same sets and repair levels as in D. Dashed line corresponds to FoldX5.1 on crystal structures repaired with *RepairPDB* (r = 0.71). (F) RMSE decrease and contributions from *BackboneMove* alone (light) and the additional part obtained with *RepairPDB* (dark). Total decrease is given on the right. (G) Number of mutations in which BuildModelBBMove moved the backbone, for each set at each repair level: raw, *BackboneMove* (BM) and *BackboneMove+RepairPDB* (BM+Rep), from light to dark. Data for A-G are given in SuppTable3.

Consistent with this interpretation, the improvement was concentrated in the 284 mutations for which FoldX^Pro^ introduced backbone rearrangements during mutation modelling. For this subset, the RMSE decreased from 1.64 to 1.37 kcal/mol (ΔRMSE = −0.27 kcal/mol, 95% CI −0.41 to −0.12; p = 0.0004, protein-level bootstrap) and the MAE from 1.18 to 1.02 kcal/mol (Figure 6B). In contrast, the two methods performed similarly for the remaining 2,143 mutations, which did not require backbone movements (RMSE 1.23 and 1.24 kcal/mol, respectively; ΔRMSE = 0.004 kcal/mol, 95% CI −0.016 to 0.025; p = 0.77; Figure 6C). Thus, the main advantage of FoldX^Pro^ arises from its ability to accommodate local structural rearrangements that cannot be captured by fixed-backbone mutation modelling.

Then we generated structural models for the 122 reference WT proteins in FSDv2 using AF3 and Boltz-2. For each protein, five models were generated and one was selected using different criteria, giving five model sets: AF3 Rank-Score (RS) and Boltz-2 Confidence Score (CS, Boltz-2 top-ranked model), AF3 Model0 (first AF3 unranked sample), and AF3 RMSD and Boltz-2 RMSD (lowest Cα RMSD to the crystal structure; see Methods). The same 2,427 mutations were then evaluated, either without repair (raw), after backbone refinement (BM), or after combining backbone and side-chain repair (BM+rep).

Before structural refinement, the prediction errors were remarkably similar for experimental and AI-generated structures. Unrepaired crystal structures yielded an RMSE of 1.42 kcal/mol, compared with 1.38-1.44 kcal/mol for the AF3 and Boltz-2 models, respectively (Figure 6D).

Structural refinement with FoldX^Pro^ improved ΔΔG predictions in every structure set, lowering the RMSE and increasing r relative to the unrepaired structures (e.g. X-ray: RMSE 1.42 to 1.25 kcal/mol, r 0.65 to 0.70). Repaired X-ray structures gave the best agreement with experiment (RMSE = 1.25 kcal/mol; r = 0.70) (Figure 6D-E). Repaired AI predicted models came close, with RMSE values of 1.30-1.32 kcal/mol and correlations of 0.68-0.69; the remaining gap to the experimental reference was small but significant (ΔRMSE = 0.04-0.07 kcal/mol; protein-level bootstrap p ≤ 0.023 for all five sets). Repairing the structures significantly reduced the RMSE in every one of the five sets (ΔRMSE = -0.07 to -0.17 kcal/mol; bootstrap p ≤ 0.011; SuppTable4). Notably, before any refinement, experimental structures were not much more accurate than AI models (RMSE 1.42 vs 1.38-1.44 kcal/mol; bootstrap p ≥ 0.49): the advantage of the crystal structures only emerged after FoldX^Pro^ repair.

The choice of AI predictor and of model-selection criterion had little influence on the final accuracy. After refinement, AF3 and Boltz-2 performed comparably (bootstrap p ≥ 0.68). Within each AI predictor, selecting the model with the lowest Cα RMSD to the experimental structure was no better than selecting on the predictor’s own ranking or confidence score (AF3, RMSE 1.30 vs 1.30 kcal/mol, bootstrap p = 0.71; Boltz-2, 1.31 vs 1.31 kcal/mol, p = 0.94), and taking the first AF3 model instead of the top-ranked one cost only 0.03 kcal/mol, a difference that did not reach significance (RMSE 1.32 vs 1.30 kcal/mol; bootstrap p = 0.08). None of these differences survived correction for multiple testing (SuppTable4). This is relevant because selection by RMSD is the only criterion that needs the experimental structure, which is not available when AI models are used in its place. Since no selection strategy confers a practical advantage, FoldX^Pro^ refinement improves mutation-effect predictions from AI-generated models with no input from an experimental structure at all.

To determine the contribution of each refinement step, we compared structures repaired only at the backbone level with those subjected to subsequent side-chain optimization. Backbone refinement alone accounted for 56-94% of the total reduction in RMSE, depending on the structure set (Figure 6F). Furthermore, structural refinement reduced the number of mutations requiring additional backbone rearrangements during mutant modelling (Figure 6G). For the crystal structures, this number decreased from 494 before repair to 284 after complete refinement, while for AI models it decreased from 717-748 to 393-429. These observations only suggest that correcting local backbone strain in the starting structure improves its suitability for subsequent mutation modelling.

### FoldX^Pro^ partially restores the local geometric variability missing from AI-generated protein structures

We next evaluated whether FoldX^Pro^ refinement could recover part of the missing variability in the original X-ray structures of the FSDv2 database. In the residues whose backbone was moved by FoldX^Pro^, AF3 RS and Boltz-2 CS models initially displayed only 21-56% of the reference variability (X-ray structures solved at <1 A resolution) in bond lengths and 47-86% in bond angles. After BackboneMove, these values reached 96-107% and 95-137%, respectively, while φ/ψ dispersion remained close to the reference (92-100%) (Figure 7A). The FSDv2 crystal structures, which in these regions were more dispersed than the reference (106-138%), moved closer to it (87-129%). Because the subsequent side-chain repair step does not modify backbone coordinates, these changes arise from the incorporation of experimentally derived backbone fragments.

**Figure 7:**
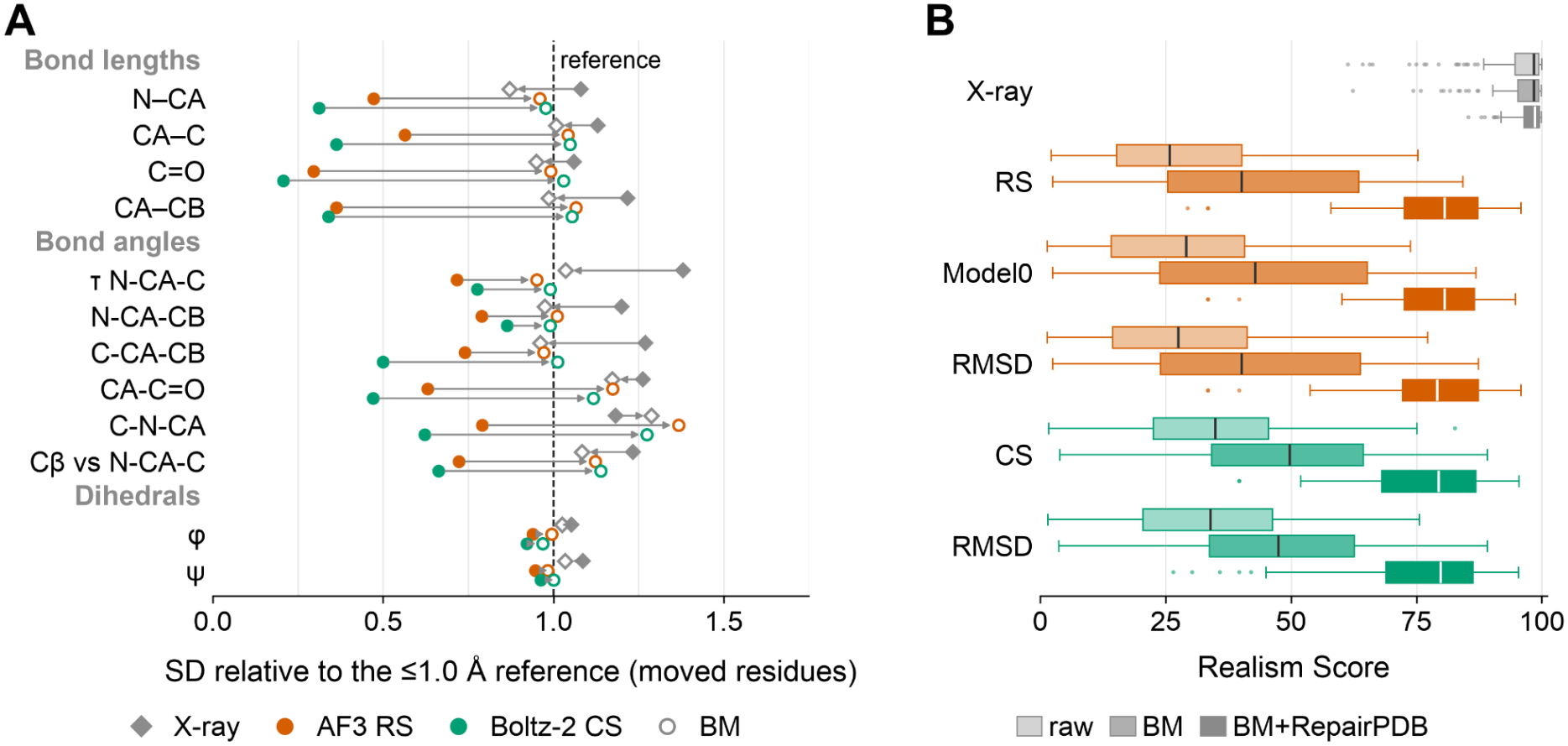
Local geometry and realism of experimental and AI-predicted structures. (A) Standard deviation of backbone bond lengths, bond angles and φ/ψ dihedrals relative to a reference set of 1,511 X-ray structures at ≤ 1.0 Å resolution (dashed line, 1), computed on the residues whose backbone was moved by BackboneMove (X-ray, 1,833; AF3 RS, 2,180; Boltz-2 CS, 2,332), for the FSDv2 crystal structures (X-ray, grey diamonds) and for AF3 RS (orange) and Boltz-2 CS (green) models, before (filled symbols) and after BackboneMove (empty symbols); arrows indicate the shift in SD. RepairPDB does not modify the backbone, so values after BackboneMove+RepairPDB are identical. For φ and ψ, the SD is the circular SD within each Ramachandran basin. (B) WhatRes realism score of the 122 FSDv2 structures for crystal structures (X-ray, grey) and the AF3 (orange) and Boltz-2 (green) model sets, unrepaired (raw), after BackboneMove only (BM) and after *BackboneMove+RepairPDB* (BM+Rep), from light to dark. Data for A-B are given in SuppTable1.

To assess whether these geometric improvements increased the overall structural realism of AI models, we used WhatRes^6^. Before repair, AF3 models had median realism scores of 26-29 and Boltz-2 models of 34-35, compared with 98 for the experimental structures (Figure 7B). Backbone refinement increased these scores to 40-43 and 47-50, respectively. After subsequent side-chain repair, the median realism scores increased further to 79-81 for AF3 and 79-80 for Boltz-2 (Figure 7B), substantially reducing the realism score difference with experimental structures.

Notably, backbone and side-chain refinement contributed differently to the observed improvements. Backbone refinement was responsible for restoring part of the experimental variability in bond lengths and angles and accounted for a substantial fraction (56-94%) of the reduction in RMSE (Figure 6F). In contrast, side-chain optimization contributed most of the improvement in the overall WhatRes realism score. These results indicate that different aspects of structural refinement affect geometric realism and energetic prediction accuracy to different extents.

## Discussion

The remarkable advances in AI-based protein structure prediction have made atomic models available for an unprecedented number of proteins, opening new opportunities for structure-based protein engineering. However, the accuracy with which these models reproduce experimental structures does not necessarily guarantee their suitability for energetic calculations, especially point-mutations^29^. An important observation found here is that the local geometry of AI-generated structures differs systematically from that of X-ray structures determined at atomic resolution (≤1 Å). Although the average bond lengths and angles are similar (the largest deviations, of about 0.75 SD, are in the AF3 CA-C bond length and C-N-CA angle), the distributions obtained from AI models are considerably narrower, with backbone bond lengths displaying only 24-57% of the variability observed in experimental structures determined at resolutions ≤1 Å. These differences suggest that AI structure predictors favour geometrically idealized conformations that do not fully reproduce the local structural variability present in experimentally determined proteins. This can be seen in the angle between the Cα→Cβ vector and the N-Cα-C plane of the 20 amino acids (Figure 1B). Such idealization may not substantially affect the predicted global fold, but it can become important when the resulting structures are used for calculations that depend on local atomic interactions. In particular, empirical force fields are sensitive to small changes in atomic distances and orientations, which can alter the balance between favourable interactions and steric repulsion.

To address these limitations, we developed FoldX^Pro^, which introduces local backbone flexibility into the FoldX energy framework using peptide fragments derived from experimental protein structures. To select an experimentally informed criteria for selecting the backbone regions to be repaired we developed TorX. TorX is a sequence-context-dependent torsional energy function based on the conformational distributions of all possible amino acid triplets that captures the influence of neighbouring residues on backbone conformational preferences. The use of short peptide fragments is particularly suited to modelling local conformational adjustments while limiting the computational complexity associated with more extensive backbone sampling. By combining experimentally observed conformations with the empirical FoldX energy function, FoldX^Pro^ can explore alternative backbone arrangements and select those that improve local interactions.

The importance of backbone flexibility was particularly evident for mutations that introduce steric clashes or require small local structural rearrangements. In the FSDv2 benchmark, FoldX^Pro^ reduced the overall RMSE of side chain repaired structures from 1.29 to 1.25 kcal/mol compared with FoldX5.1. The improvement was concentrated in the 284 mutations for which backbone movements were introduced. In those cases the RMSE decreased from 1.64 to 1.37 kcal/mol. Mutations that did not require backbone rearrangements showed little difference between the two methods.

This indicates that the principal advantage of FoldX^Pro^ is not a uniform improvement across all mutations but its ability to correct a subset of difficult predictions for which fixed-backbone modelling introduces substantial errors. The staphylococcal nuclease A109V mutation illustrates this effect: a small local backbone rearrangement relieves steric conflicts and brings the predicted destabilization much closer to the experimentally measured value. These results emphasize that allowing modest backbone movements can be essential for accurately describing the energetic consequences of amino acid substitutions. Backbone refinement also reduced the number of mutations requiring additional backbone movements during mutant modelling, suggesting that part of the local strain is already relieved before the mutation is introduced. Importantly, these improvements were observed for both experimental and AI-generated structures.

After complete refinement, mutation predictions obtained from AF3 and Boltz-2 models approached those obtained from experimental structures, with RMSE values of 1.30-1.32 kcal/mol, compared with 1.25 kcal/mol for experimental structures. As observed for X-ray structures, gains in prediction accuracy for AF3 and Boltz-2 were concentrated among mutations for which refinement introduced backbone movements (SuppFigure1). For these mutations, RMSE decreased from 1.86 to 1.48 kcal/mol for AF3 RS (402 mutations) and from 1.90 to 1.57 kcal/mol for Boltz-2 CS (393 mutations). These results point to a trade-off between the quality of the starting structure and the amount of backbone flexibility needed during mutation modelling. With each successive level of refinement, fewer mutations required backbone rearrangements, and the predictions became more accurate. This only suggests that, on less refined structures, many of the backbone movements introduced during mutation modelling compensate for pre-existing local strain rather than reflect genuine mutation-induced rearrangements. Once this strain has been relieved in the wild-type structure, backbone flexibility is needed only where the mutation itself demands it, as in the staphylococcal nuclease A109V example, and the predictions improve. Thus repair of the starting structure is therefore preferable to relying on backbone flexibility at the mutation step alone.

Before structural refinement, experimental structures did not provide significantly more accurate ΔΔG predictions than AI-generated models, despite their greater geometric realism. This, in principle, could indicate that the over-idealized geometry of AI models did not by itself compromise ΔΔG predictions.

However, it is important to mention that in part the similar RMSE values obtained for the FSDv2 database with both experimental and AI non repaired models is due to different causes. While in X-ray structures there are some very badly predicted mutations, in AI models this number is smaller but there is an overall worse prediction for the rest. As a result, the RMSE is similar (SuppFigure2): the destabilizing mutations worst predicted on the crystal structures have much larger errors on the X-ray structures than on the AI models, whereas the remaining mutations are predicted better on the X-ray structures than on the AI models. When repairing the backbone, FoldX^Pro^ corrects the very bad defects of crystal structures and barely changes the prediction of the remaining mutations, whereas in AI models it corrects smaller errors spread over all destabilizing mutations. For stabilizing mutations, repair does not improve the predictions in any of the structure types (SuppFigure2). Thus, repaired experimental structures outperform repaired AI models. Importantly, the choice of AI predictor or model-selection criterion had little influence on ΔΔG accuracy after refinement. Even selecting the AI model closest to the experimental structure did not provide an advantage over selection by the predictor’s confidence score, and only a small one (0.03 kcal/mol) over using the first generated model. This suggests that, within the models examined here, appropriate structural refinement is more important for mutation-effect prediction than relatively small differences in global structural accuracy.

Structural refinement by FoldX^Pro^ also increased the geometric realism of AI-generated models. The use of experimentally derived backbone fragments partially restored the distributions of bond lengths and angles observed in high-resolution X-ray structures, while the subsequent side-chain optimization further improved their local geometry.

FoldX^Pro^ thus reconciles AI-predicted and crystal structures from opposite directions: it widens the over-narrow bond-length and angle distributions of AF3 and Boltz-2 models and narrows the over-dispersed ones of the crystal structures, bringing both close to the variability of atomic-resolution structures (Figure 7A). As a result, the median WhatRes realism scores of AI-generated models increased from 26-35 before repair to 79-81 after complete refinement, approaching the median score of 98 obtained for experimental structures. Interestingly, the contributions of backbone and side-chain refinement differed depending on the property evaluated. Backbone refinement accounted for most of the improvement in ΔΔG accuracy and restored part of the experimental variability in backbone geometry, whereas side-chain optimization produced the largest increase in the overall realism score. This distinction suggests that geometric realism, as measured across multiple structural descriptors, and suitability for energetic calculations are related but not equivalent properties. Improving structural realism does not necessarily guarantee a proportional improvement in ΔΔG predictions, and both aspects should be considered when evaluating structures for computational protein engineering.

Taken together, our results demonstrate that the structural accuracy achieved by current AI prediction methods should not be confused with the local geometric realism of experimental structures, and that both benefit from structural repair before energetic calculations. Although AF3 and Boltz-2 generate highly accurate protein models, their backbone geometries are systematically over-idealized relative to atomic-resolution experimental structures. FoldX^Pro^ addresses this limitation by combining experimentally derived backbone conformations with an empirical energy function, improving both prediction of mutation-induced stability changes and structural realism score. AI structural models are not yet energetic templates, refinement with FoldX^Pro^ makes them compatible with the physical force field constraints. Raw AI structural models are not yet energetic templates until FoldX^Pro^ refinement restores the local geometric variability that a physical force field requires. The final message is simple: repair it first.

## Methods

### Construction of peptide fragment databases

Two peptide fragment databases, PepXDB_5k and PepXDB_120k, were constructed from experimentally determined structures deposited in the Protein Data Bank (PDB)^24^. PepXDB_5k was generated from approximately 5,000 crystallographic structures with resolutions ≤1.5 Å, filtered at 90% sequence similarity to reduce redundancy. PepXDB_120k was generated from approximately 120,000 crystallographic structures with resolutions ≤2.5 Å. Protein structures were digested into overlapping peptide fragments using a sliding-window approach.

Fragments containing missing residues, chain discontinuities or terminal positions lacking the required neighbouring residues were excluded. The resulting PepXDB_5k database contained approximately 1.7 million tripeptides and was used for backbone fragment replacement. Fragments ranging from 3 to 45 residues were also generated for additional applications. PepXDB_120k contained approximately 70 million tripeptides and was used to derive sequence-dependent backbone conformational distributions. Longer fragments were also generated, yielding approximately 60 million fragments for each length.

PepXDB_5k is distributed as a single SQLite file and is publicly available for download from the FoldX^Pro^ website (https://foldxsuite.crg.eu/).

### Sequence-dependent backbone torsional energy (TorX)

The original FoldX main-chain entropy term was based on the Ramachandran probability distributions of individual amino acids, with limited treatment of neighbouring residue effects. In FoldX^Pro^, we derived TorX, a sequence-dependent torsional energy function based on experimentally observed tripeptide conformations. In this study, TorX was used only by BackboneMove, to detect the backbone windows to be repaired; all ΔΔG values were computed without it, with the FoldX5.1 main-chain entropy term.

For each of the 8,000 possible amino acid triplets, the backbone dihedral angles φ and ψ of the central residue were extracted from PepXDB_120k. Two-dimensional density maps were calculated on a grid spanning -180° to 180° in both dimensions, with grid points separated by 10°. Each observed conformation contributed to its four neighbouring grid points through bilinear weighting, providing a smoothed estimate of the conformational density. Each observation was given a total weight of 1/N, where N is the number of observations of that triplet, and every grid point was first assigned a baseline pseudocount of 1/(1,296 N). The 1,296 grid values of each triplet therefore sum to 1 (to within 1/N) and are discrete probabilities; the baseline keeps the logarithm finite for unobserved conformations.

The local torsional energy of a residue was calculated from the probability density associated with its sequence context and backbone conformation:

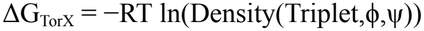

where Density(Triplet,ϕ,ψ) is the normalized probability, read at the grid point at the lower corner of the 10° × 10° cell that contains (ϕ,ψ), of the corresponding tripeptide, R is the gas constant (1.987 × 10⁻³ kcal mol⁻¹ K⁻¹) and T (298 K) is the temperature, so that ΔGTorX is expressed in kcal/mol. BackboneMove uses ΔGTorX to select and rank the windows to be repaired. It considers every window of three consecutive residues that has a residue on each side and no chain break; windows that include a residue in an α-helix or β-strand are considered only if at least one of their residues has ΔGTorX > 9.5 kcal/mol, whereas windows in loops and turns are always considered if ΔGTorX > 7.0 kcal/mol. The windows are processed in decreasing order of their summed ΔGTorX, so that the backbone regions with the least favourable conformations are repaired first (see below), whereas the candidate conformations are evaluated with the FoldX energy function. The per-residue ΔGTorX values can be obtained with the QualityControl command (Figure 3). Global TorX energies were obtained by summing the local torsional energies of residues with defined backbone dihedral angles. The command computes the TorX energies by residue for any file in PDB format with this syntax:

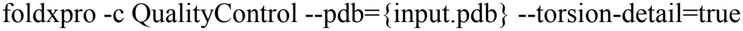

### Evaluation of TorX against crystallographic resolution

To evaluate the sensitivity of TorX to structural quality, two datasets of experimentally determined structures were assembled: 30 SH3 domain structures and 585 T4 lysozyme structures, all determined by X-ray crystallography at resolutions ≤3 Å. The dataset is available at DOI: 10.5281/zenodo.24115674.

Structures within each family were compared using a common set of residues for which φ and ψ angles were defined in at least 99% of the structures. These regions comprised 48 residues for SH3 domains and 138 residues for T4 lysozyme. Structures missing any of the selected residues were excluded, resulting in 30 SH3 and 482 T4 lysozyme structures.

Per-residue TorX energies were calculated using QualityControl and summed across the common residue set to obtain a global TorX energy for each structure. The relationship between global TorX energy and crystallographic resolution was evaluated using linear regression and Pearson correlation. The structures evaluated here represent a negligible fraction (<0.2%) of the PepXDB_120k database. Restricting the analysis to structures at ≤2.5 Å, the correlation was maintained for T4 lysozyme (r = 0.56, n = 465) but decreased for SH3 domains (r = 0.27, n = 27).

TorX global energies were calculated using the FoldX^Pro^ QualityControl command. The command computes the total energy as the sum of the TorX energies per residue using overlapping triplets along the protein sequence in a sliding window manner. The syntax of the command is as below:

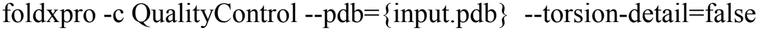

The fraction of residues with TorX energies greater than 7 kcal/mol was calculated for different resolution intervals. Confidence intervals were estimated by bootstrapping over structures.

### Fragment-based backbone modelling

Backbone movements were introduced through the Bridging procedure, which replaces a selected backbone region with an experimentally observed peptide fragment compatible with the surrounding structure.

For each region to be modelled, geometric descriptors were calculated from the backbone atoms of the anchoring residues. These included the Cα-Cα and N-C distances between the anchors, two backbone angles and a dihedral angle describing their relative orientations. Candidate fragments were retrieved from PepXDB_5k using these descriptors, with tolerances of 0.25 Å for distances and 5° for angles.

To reduce redundancy during fragment retrieval, backbone dihedral angles were discretized into bins of 3°, 5° or 10°. The resulting conformational codes were stored in the fragment database and used to exclude geometrically redundant conformations. A bin size of 10° was used in the present study to balance conformational sampling and computational cost.

Retrieved fragments were superimposed onto the anchoring residues and inserted into the protein structure. Candidate conformations introducing backbone-backbone steric clashes were discarded. Small distortions in peptide carbonyl geometry introduced during fragment superposition were corrected when necessary. The remaining conformations were subjected to side-chain optimization using the FoldX^Pro^ energy function, and the energetically preferred conformation was selected.

Three-residue fragments were used for backbone repair, whereas fragments of three to six residues were used during mutation modelling. The fragment database and search parameters can be modified to increase conformational sampling when required.

### Structural repair with FoldX^Pro^

Structural refinement with FoldX^Pro^ was performed in two consecutive steps. First, BackboneMove identified local three-residue windows with unfavourable TorX energies and attempted to improve their conformations through fragment replacement. Candidate backbone conformations were evaluated using the FoldX energy function; TorX was used only to detect the windows, not to evaluate the candidates. Regions were processed according to their energetic priority. Second, the resulting structures were subjected to the conventional RepairPDB procedure to optimize side-chain conformations and local interactions without further modifying the backbone. All commands are part of the FoldX^Pro^ suite. The syntax is as described below:

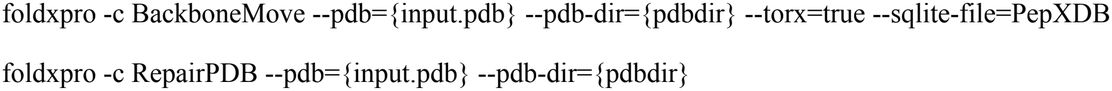

The --sqlite-file parameter must be set to the path of the PepXDB SQLite database file or to a direct access in the working directory.

For comparison, structural repair with FoldX5.1 was performed using RepairPDB alone, which optimizes side-chain conformations while keeping the backbone fixed. Residue energies (Figure 5C, F) were computed with the FoldX^Pro^ SequenceDetail command on both models. The syntax is as described below:

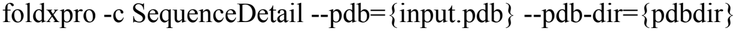

### Modelling point mutations with backbone flexibility

Mutations were introduced using the FoldX^Pro^ BuildModelBBMove command, which extends the conventional FoldX mutation-modelling procedure by allowing local backbone rearrangements. FoldX^Pro^ only accepts input structures in PDB format; any other format must be converted. Before mutation modelling, each wild-type structure was prepared at three repair levels: unrepaired (raw), after BackboneMove (BM), and after BackboneMove followed by RepairPDB (BM+Rep), as described above. Mutations were then modelled on each of these structures with the following syntax:

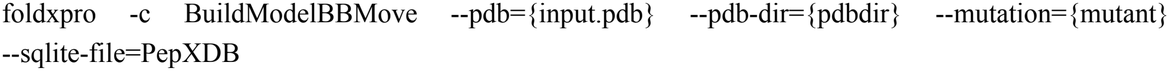

The values within curly brackets are user defined; the parameter mutation is specified as WCNM, where W is the one-letter code of the wild-type residue, C the chain identifier in the PDB file, N the residue number in the PDB file and M the one-letter code of the mutant residue (e.g., AB122D for Ala122 of chain B mutated to Asp). The --torx option was set to true for BackboneMove, where TorX is used to detect the windows to be repaired. In BuildModelBBMove it has no effect, as the windows to be moved are selected around the mutation and evaluated with the FoldX5.1 force field. The --sqlite-file parameter must be set to the path of the PepXDB SQLite database file or to a direct access to it in the working directory.

For each mutation, Bridging was used to model alternative backbone conformations and local side-chain optimization sequentially, first modelling the residue to mutate and then modelling its neighbours. Candidate conformations were evaluated with the FoldX^Pro^ energy function, and the energetically preferred model was selected. To maintain a consistent reference state for ΔΔG calculations, the same backbone fragments explored for the mutant were also considered for the corresponding wild-type structure. This procedure minimizes artefacts associated with comparing structures subjected to different conformational sampling. Mutation-induced stability changes were calculated as the difference between the predicted folding energies of the mutant and wild-type structures:

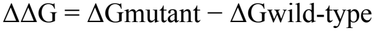

Positive values indicate destabilizing mutations under the FoldX convention. A mutation was considered to require backbone movement when the model selected by BuildModelBBMove included a backbone rearrangement. The number of such mutations was recorded for each structure set and repair level (Figure 6G). For the comparison with FoldX5.1 (Figure 6B-C), the benchmark was divided according to the BM+Rep crystal structures into mutations with backbone movement (n = 284) and without backbone movement (n = 2,143).

For FoldX5.1, mutations were modelled using BuildModel after conventional side-chain repair, without introducing backbone movements. The TorX main chain entropy parameter (--torx) does not exist for FoldX5.1. Point mutations are modelled using the BuildModel command. The syntax is as described below:

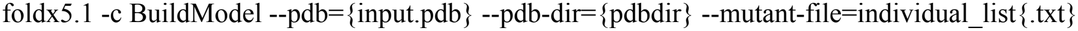

The values within curly brackets are user defined; the parameter mutant-file points to a file containing the mutation in the same format as in FoldX^Pro^ ending with a semicolon. The name of the file has to start with ‘individual_list’ accepting any user-defined suffix.

To compare with FoldX5.1, wild-type structures can only be repaired using the RepairPDB command.

### FoldX Stability Dataset version 2 (FSDv2)

Mutation-effect predictions were benchmarked using an updated version of the FoldX Stability Dataset (FSDv2), derived from the dataset previously used for FoldX5.1 validation. The dataset comprises 2,427 experimentally characterized single-point mutations distributed across 122 wild-type protein structures determined by X-ray crystallography at resolutions better than 2.5 Å. Of the 1,758 mutations found in ThermoMutDB^30^ with the same experimental value (within 0.3 kcal/mol), 98% were measured by equilibrium chemical (53%) or thermal (45%) denaturation monitored by fluorescence, circular dichroism or differential scanning calorimetry.

A small number of multimeric entries were converted into monomeric structures to obtain a consistent dataset suitable for structure-based stability calculations. The mutations, experimental ΔΔG values and FoldX5.1/FoldX^Pro^ predictions are listed in SuppTable3, and the structures are available at DOI: 10.5281/zenodo.23338724. Eight of the 122 FSDv2 structures (107 mutations) are also present in PepXDB_5k; their predictions did not improve more with backbone repair than those of the remaining proteins, indicating that fragments taken from the same structure did not bias the results.

### Generation and selection of AI-predicted protein structures

Protein structures were predicted using AF3 version 3.0.0 and Boltz-2 version 2.2.1. For each of the 122 wild-type proteins in FSDv2, the sequence corresponding to the mutated chain was used to generate five structural models. No experimental templates, additional protein chains or ligands were provided.

AF3 predictions were generated from JSON input files and executed locally using Apptainer and the official run_alphafold.py pipeline with default parameters. Multiple sequence alignments were generated through the standard data pipeline using JackHMMER against the default sequence databases. Five samples were obtained using one random seed per protein.

Boltz-2 predictions were generated from equivalent YAML input files. Multiple sequence alignments were obtained using the ColabFold MSA server^31^. Predictions were performed locally using default parameters, except that the number of recycling steps was set to five and five models were generated per protein.

Predicted structures were converted from mmCIF to PDB format and renumbered to match the corresponding experimental structures and the mutation nomenclature in FSDv2.

Representative models were selected according to three criteria: (i) the highest ranking score for AF3 or confidence score for Boltz-2; (ii) the lowest Cα RMSD to the corresponding experimental structure; and (iii) for AF3, the first generated model (Model0), used as an unranked reference. RMSD values were calculated after structural superposition in YASARA^32^ using the SHEBA alignment method^33^.

The resulting comparison included three AF3 model sets (RS, Model0 and RMSD) and two Boltz-2 model sets (CS and RMSD). Selection by RMSD used the experimental structure and was included as a retrospective reference rather than as a prospective selection strategy.

### Structural refinement and mutation predictions from AI models

Each experimental and AI-generated structure was evaluated at three levels of refinement: without repair (raw), after backbone refinement with BackboneMove (BM), and after backbone refinement followed by side-chain optimization with RepairPDB (BM+Rep).

For each structure set and refinement level, the 2,427 mutations in FSDv2 were modelled using BuildModelBBMove, and the predicted ΔΔG values were compared with experimental measurements.

The contribution of backbone and side-chain refinement was assessed by comparing prediction errors before repair, after BackboneMove and after the complete refinement procedure. The number of mutations requiring backbone rearrangements during BuildModelBBMove was also recorded for each structure set and refinement level.

### Atomic-resolution reference structures and geometric analysis

To characterize the local geometric properties of AI-generated structures, a reference dataset of X-ray structures determined at resolutions ≤1.0 Å was assembled from the RCSB PDB on October 19, 2026. The initial dataset contained 1,660 entries, including 10 joint X-ray/neutron structures. For each entry, the first protein chain containing at least 30 residues was selected from the first structural model. After excluding entries without a protein chain meeting this criterion, 1,511 chains remained.

Backbone geometric descriptors were calculated for standard amino acid residues, using the first alternate conformation where multiple locations were present. The descriptors included backbone bond lengths (N-Cα, Cα-C, C=O and Cα-Cβ), bond angles (N-Cα-C, N-Cα-Cβ, C-Cα-Cβ, Cα-C=O and C-N-Cα), the orientation of the Cα-Cβ bond relative to the N-Cα-C plane, and the φ and ψ dihedrals. The inter-residue C-N-Cα angle and the dihedrals were calculated only when the distance between the carbonyl carbon of one residue and the nitrogen of the following residue was below 2.0 Å. The same descriptors were calculated for the FSDv2 experimental structures and the AF3 RS and Boltz-2 CS models, as deposited or predicted and after BackboneMove. For Figure 7A, only the residues whose backbone was moved by BackboneMove (any of N, Cα, C or O displaced by more than 0.001 Å) were considered, and the same residues were measured before and after BackboneMove; RepairPDB does not modify the backbone, so the values after BackboneMove+RepairPDB are identical.

For each geometric descriptor, the standard deviation across a structure set was divided by the corresponding standard deviation in the atomic-resolution reference dataset. A normalized value of one therefore represented the variability observed in the reference structures. For φ and ψ, the standard deviation was computed as the circular standard deviation within each Ramachandran basin (αR: φ < 0, −120° ≤ ψ < 50°; β/PPII: φ < 0, other ψ; left-handed: φ ≥ 0), pooled over basins, excluding glycine and proline. For the distributions in Figure 1A, each descriptor value was expressed in units of the reference standard deviation, z = (x − μ_ref)/σ_ref, grouped into 110 bins between −3.5 and 3.5, and each histogram was scaled to its maximum height; mean differences between structure sets are reported in the same units.

### Evaluation of structural realism

Structural realism was assessed using WhatRes, as described in the companion study^6^. WhatRes evaluates local geometric descriptors, including bond lengths, bond angles, backbone and side-chain torsions, and atomic contacts, against reference distributions derived from high-resolution experimental structures. The framework accounts for the dependence of geometric descriptors on experimental resolution and uses a classifier trained to distinguish experimental from predicted protein structures. The resulting realism score ranges from 0 to 100, with higher values indicating closer agreement with experimentally observed geometry.

Realism was evaluated for the 122 FSDv2 experimental structures and the five AI model sets, each unrepaired (raw), after BackboneMove (BM) and after BackboneMove+RepairPDB (BM+Rep). Because WhatRes does not use FoldX energy terms, it provides an assessment of structural geometry independent of the energy function used for refinement and ΔΔG prediction.

### Statistical analysis

Prediction accuracy was evaluated using the root-mean-square error (RMSE), mean absolute error (MAE) and Pearson correlation coefficient between predicted and experimentally measured ΔΔG values. Paired comparisons between prediction methods or structure sets were performed using paired t-tests and Wilcoxon signed-rank tests on absolute prediction errors. To account for the non-independence of mutations belonging to the same protein, differences in RMSE were additionally assessed using a protein-level bootstrap with 10,000 resamples of the 122 proteins. Two-sided p-values and 95% confidence intervals were derived from the bootstrap distributions. Unadjusted p-values are reported in the main text. Holm-Bonferroni-adjusted p-values for the relevant families of comparisons and across all comparisons are provided in SuppTable4.

### Use of AI-assisted tools

The authors used Claude and ChatGPT for assistance with analysis/plotting code and manuscript editing; all outputs were reviewed and verified by the authors, who take full responsibility for the content.

## Supporting information

SuppFigure1

SuppFigure2

SuppTable1

SuppTable2

SuppTable3

SuppTable4

## Availability

FoldX^Pro^ software is distributed under a proprietary license as a self-contained executable. It can be downloaded publicly at https://foldxsuite.crg.eu. Licenses are freely available and yearly renewable for academic users after registration on the website and are available under commercial license for-profit organizations or companies. The PepXDB_5k database is freely available as a SQLite dump at https://foldxsuite.crg.eu, and the TorX triplet-specific density maps are included in the Supplementary Materials as .h files.

## Acknowledgments

We acknowledge support of the Spanish Ministry of Science and Innovation through the Centro de Excelencia Severo Ochoa (CEX2020-001049-S, MCIN/AEI/10.13039/501100011033), and the Generalitat de Catalunya through the CERCA programme. We are grateful to the CRG Core Technologies Programme for their support and assistance in this work, Technology & Business Development Office (TBDO) for support with FoldX licensing information, the CRG Tecnologías de Información y Comunicación (TIC) for assistance with web hosting, and the Scientific Information Technologies (SIT) for distributed computing. We appreciate all the feedback from the members of the L.S. lab. This work has received funding from the European Research Council (ERC) under the European Union’s Horizon 2020 research and innovation programme (grant agreement No. 101020135). VIB PIs have received funding from FWO.

