## Supplementary figures and images for "Reconciling AI and X-ray with FoldX^Pro^, repair it first"

### SuppFigure1

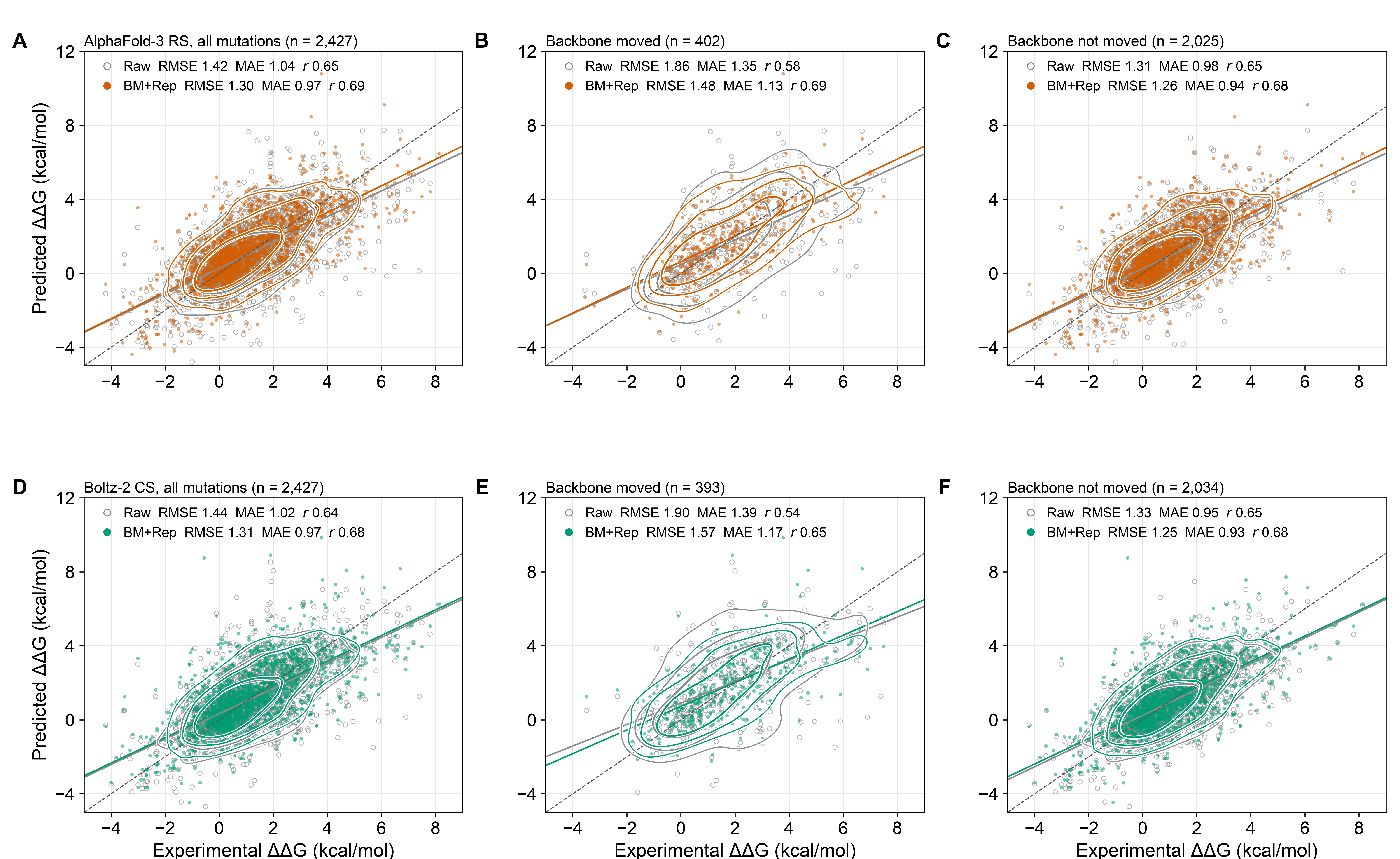

### SuppFigure2

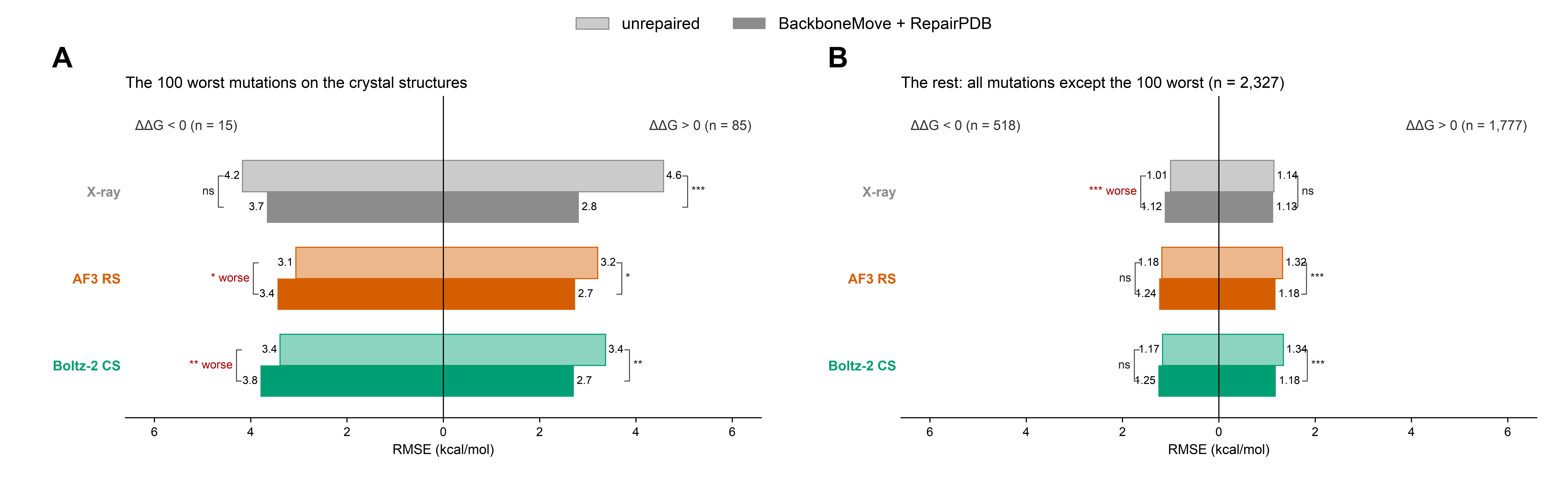
