## Supplementary for "Reconciling AI and X-ray with FoldX^Pro^, repair it first"

### Supplementary Figures

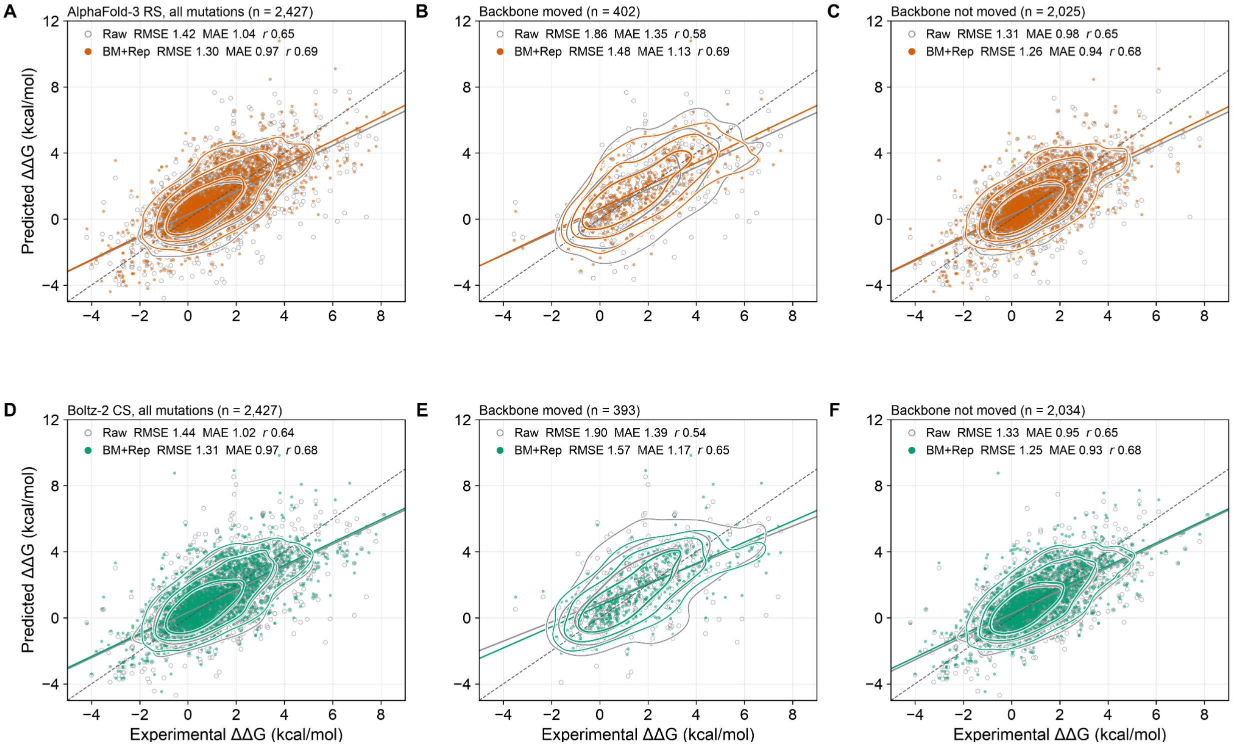


***SuppFigure1:*** **Accuracy of $FoldX^{Pro}$ $\Delta\Delta G$ predictions on AI-predicted structures before and after repair**. Predicted values versus experimental $\Delta\Delta G$ (kcal/mol) for the FSDv2 dataset calculated with $FoldX^{Pro}$ on AF3 RS (A-C) and Boltz-2 CS (D-F) models, either unrepaired (Raw; empty grey circles) or after BackboneMove+RepairPDB (BM+Rep; filled orange dots for AF3, green for Boltz-2). Contour lines are kernel density estimates enclosing 50%, 75% and 90% of the points of each set; solid lines are least-squares fits, and the dashed line is the identity. RMSE, MAE (kcal/mol) and Pearson correlation coefficient (r) are given in each panel. (A, D) All 2,427 mutations. (B, E) Subset of mutations in which $FoldX^{Pro}$ moved the backbone on the repaired model (AF3, 402; Boltz-2, 393). (C, F) Subset of mutations that did not require moving the backbone (AF3, 2,025; Boltz-2, 2,034). Data are given in SuppTable3.

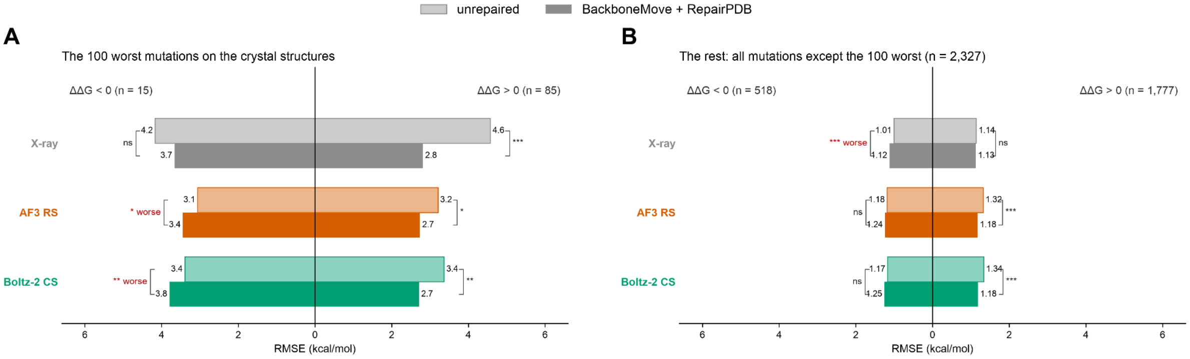

***SuppFigure2:*** **Repair corrects a few large errors on crystal structures and smaller errors spread over all mutations on AI models.** RMSE (kcal/mol) of FoldXPro $\Delta\Delta G$ predictions for the FSDv2 dataset on crystal structures (X-ray, grey) and on AF3 RS (orange) and Boltz-2 CS (green) models, unrepaired (light bars) and after BackboneMove+RepairPDB (dark bars). (A) The 100 mutations with the largest unrepaired error on the crystal structures; (B) all other mutations ($n = 2,327$). In each panel, mutations with experimental $\Delta\Delta G > 0$ (destabilizing) are shown to the right and those with $\Delta\Delta G < 0$ (stabilizing) to the left; the bar length is the RMSE and n is given for each side (mutations with $\Delta\Delta G = 0$ are not included). Brackets give the significance of the change on repair (paired bootstrap, 10,000 resamples of the mutations): ns, not significant; *, $p < 0.05$; **, $p < 0.01$; ***, $p < 0.001$; “worse” (red) marks a significant increase of the error. Data are given in SuppTable3.

### Supplementary Tables

***SuppTable1 (SuppTable1.xlsx).*** Local-geometry reference set and data of Figures 1 and 7: the 1,660 X-ray entries at $\leq 1.0$ Å resolution (PDB IDs, selected chain and resolution; 1,511 chains used, 149 excluded); for every descriptor, the distribution in units of the reference SD, its mean and its median for the reference and the AF3 RS and Boltz-2 CS models as predicted (Figure 1A); the mean, SD and SD relative to the reference of each descriptor over all residues for the reference, the FSDv2 crystal structures and the AF3 RS and Boltz-2 CS models before and after BackboneMove; the C$\beta$ vs N-CA-C angle per amino acid (Figure 1B); the side-chain tip displacement per residue type (Figure 1C); the SD relative to the reference of each bond length, bond angle and $\varphi/\psi$ dihedral on the residues moved by BackboneMove, before and after BackboneMove (Figure 7A); and the WhatRes realism of each FSDv2 structure at each repair level (Figure 7B).

***SuppTable2 (SuppTable2.xlsx).*** TorX energy versus resolution for the SH3 ($n = 30$) and T4 lysozyme ($n = 585$) crystal structures of Figure 3: per-residue TorX, global TorX over the common residues, linear fits (Figure 3A-B), percentage of high-TorX residues per resolution bin with bootstrap 95% confidence intervals (Figure 3C-D).

***SuppTable3 (SuppTable3.xlsx).*** Experimental and predicted $\Delta\Delta G$ (kcal/mol) for the 2,427 FSDv2 single mutants with FoldX5.1, FoldX classic (FoldXPro with TorX and backbone moves disabled) and FoldXPro on crystal structures and on AlphaFold-3 and Boltz-2 models (RS, Model0, RMSD and CS selections), unrepaired (raw), after BackboneMove only (BM) and after BackboneMove + RepairPDB (Rep); summary metrics (RMSE, MAE, r) and number of mutations in which BuildModelBBMove moved the backbone, for every set and repair level (Figure 6A-G); backbone-moved and not-moved subsets (Figure 6B-C, SuppFigure1); absolute error of each mutation and RMSE of the 100 mutations with the largest error on the crystal structures and of the rest, with paired bootstrap tests of the change on repair (SuppFigure2).

***SuppTable4 (SuppTable4.xlsx).*** Paired statistical comparisons between methods and structure sets: $\Delta$RMSE with protein-level bootstrap 95% confidence intervals, bootstrap, paired t-test and Wilcoxon p-values, and Holm-adjusted p-values within each comparison and across all comparisons.
